# Cocaine’s Modulation of the Default Mode Network and its Interactions

**DOI:** 10.64898/2026.12.02.770923

**Authors:** Jeri Keitzer, Samia Shuchi, Luis Colon-Perez

**Affiliations:** Department of Pharmacology and Neuroscience, University of North Texas Health Science Center, 3500 Camp Bowie Blvd, Fort Worth, TX, 76107, United States of America

**Keywords:** Cocaine, small animal imaging, pharmaco-fMRI, default-mode network

## Abstract

CUD is a progressive brain disorder with several alterations in the neurobiology that go beyond the activity of discrete brain regions, pointing to CUD as a brain network dysfunction. Specifically, the DMN is one of the most implicated brain networks in substance abuse disorders. Here we described results from pharmaco-fMRI in cocaine-naive rats to characterize how acute cocaine exposure reorganizes canonical resting-state networks. Using group independent component analysis, power spectral density, seed-based functional connectivity, and ROI-to-ROI graph connectivity, we identified alterations in rodents’ DMN and supporting RSNs following cocaine administration. We identified two additional empirical networks — the DMN, a dorsal posterior association network (dpAN), and a cerebellar brainstem network (CBN) — and compared each between saline and cocaine. In addition, an analysis employing the triple network (DMN, Salience Network, and Executive Control Network) suggests that cocaine impairs more connections between networks rather than within. In conclusion, we show evidence of altered DMN and supporting RSN following administration of cocaine, and such changes support the network dysfunction postulate of CUD.

## Introduction

Cocaine use continues to be a health problem, with the World Health Organization reporting global production reached record highs in 2025, described in the media as a “cocaine boom”.^1,2^ The recent wave underscores that even though cocaine use is not new and has been a problem since the 70s, with commensurate investigative effort in understanding the consequences of cocaine use in behavior and neurobiology, we still lack adequate therapies for cocaine use disorder (CUD). *CUD is a progressive brain disorder with several alterations in the neurobiology, behavior, and physiology of users that go beyond the activity of discrete brain regions in a task or brain activity during behavior*,^3^ pointing to <u>CUD as a brain network dysfunction</u>. Using the 0/3crit model of cocaine addiction provides evidence of brain-wide hypoactivity due to chronic cocaine use, which is associated with the development of pathological drug-use behaviors.^4^

Resting-state (RS, a task-independent measure of brain connectivity) fMRI^5^ is a powerful tool that allows repeated longitudinal measures with a temporal resolution of seconds, enabling quantification of RS functional connectivity (RSFC) and resting-state networks (RSN).^6^ Our prior work shows chronic cocaine use causes RSFC hyperconnectivity in the amygdala, anterior cingulate, striatum, and prefrontal cortex, which is reversed by forced abstinence to levels before drug use;^6^ highlighting the advantages of longitudinal studies that tease apart the spatiotemporal network interactions accompanying cocaine use.^7^ In a study on resistance to punishment, RSFC differences between the orbitofrontal cortex to medial striatum and prelimbic to ventral striatum define circuit-level interaction mediating go and stop signals, respectively. It is the imbalance of these two RSFC signals that relates to drug-seeking resistance to punishment.^8^ The insights from this work suggest a complex interaction spanning a large portion of the brain.

An important resting state network that covers a large portion of the brain is the default mode network (DMN). Among all RSNs, the DMN is one of the most implicated in substance abuse disorders. The DMN is made of an anterior midline division (medial prefrontal and anterior cingulate) and a posterior division (posterior cingulate cortex and precuneus); additional hubs include the lateral temporal cortex, inferior parietal lobe, and hippocampal components^9^. In CUD patients, resting connectivity of the anterior DMN — which contributes to the attribution of personal value and to emotional regulation — tends to be reduced, whereas connectivity of the posterior DMN — which directs attention toward the internal world — tends to be increased; this anterior–posterior imbalance is associated with craving and relapse, and is thought to deepen with continued drug use^10^. Importantly, the imbalance is state-dependent; DMN engagement is most prominent during withdrawal and preoccupation and is reduced during intoxication, with acute administration reported to produce the opposite configuration to that seen in abstinent users. Acute and chronic drug exposure may therefore act on the DMN in opposing directions; however, direct validation of this inference is hindered by unknowns in human studies and limited controls.

The rat is well suited for interrogating this architecture directly; rodents express a DMN comprising orbital, prelimbic and cingulate cortices, auditory and temporal association cortex, posterior parietal cortex, retrosplenial cortex and dorsal hippocampus, which map respectively onto human orbitofrontal cortex, medial prefrontal/anterior cingulate cortex, inferior temporal gyrus, inferior parietal cortex, posterior cingulate cortex and parahippocampal gyrus/hippocampus. Granular and dysgranular retrosplenial cortex is the homolog of human posterior cingulate cortex and therefore constitutes the posterior division of the rodent DMN. The chief structural difference from the human network is that connectivity between anterior and posterior cingulate cortices occupies the entire medial ridge in the rat rather than remaining focal as in humans.^11^

In research with human participants, cocaine is administered exclusively to experienced or dependent users, for ethical and cardiovascular-safety reasons and the risk of addiction. The established alternative is to substitute a stimulant that shares cocaine’s mechanism. Volkow and colleagues used PET to compare the responses of cocaine-dependent subjects and non-dependent controls to intravenous methylphenidate, a dopamine transporter blocker that, like cocaine, raises synaptic dopamine^12^. However, as it stands, we have no understanding of its effects on the naive brain. Here we used pharmacological fMRI in cocaine-naive rats to characterize how acute cocaine exposure reorganizes canonical resting-state networks. Using group independent component analysis, power spectral density, seed-based functional connectivity, and ROI-to-ROI graph connectivity, we identified three networks — the DMN, a dorsal posterior association network (dpAN), and a cerebellar brainstem network (CBN) — and compared each between saline and cocaine sessions.

## Methods

### Animals

Adult male (n = 6) Sprague Dawley rats were purchased from Charles River Laboratories (Raleigh, North Carolina). The Department of Laboratory Animal Medicine at the University of North Texas Health and Science Center provided care for rats in this study, and the Institutional Animal Care and Use Committee at the University of North Texas Health and Science Center approved all experiments (#: 2022-0008).

### Functional Magnetic Resonance Imaging

Rats were scanned in a cryogen-free MRI 7T magnet (MRS*DRYMAG7017, MR Solutions, UK) All rats underwent two imaging sessions. BOLD-fMRI images were collected using a one-shot echo-planar imaging (EPI) sequence with the following parameters, established to increase reproducibility. We modified the TR = 2s and the final resolution to 0.48 × 0.48 × 1.3 mm. Anatomic scans for image overlay and reference-to-atlas registration were collected using a T2W image (spatial resolution = 0.12 × 0.12 × 1.3 mm^3^).

We collected images while rats were sedated using an effective low anesthetic concentration (0.02 mg kg^-1^ medetomidine [s.c.] and 0.5% isoflurane [inhalant]), with parameters introduced by the StandardRat consortium^13,14^ established to promote reproducible practices and pipelines for rat MRI data for the robust detection of functional connectivity in preclinical animal models.^13,14^

### Preprocessing

The preprocessing of fMRI images was conducted using the open-source RABIES software (https://github.com/CoBrALab/RABIES)^15^. For both the anatomical and functional images, extra-space around the brain was automatically cropped (3dAutobox, AFNI)^16^. Temporal spikes were corrected for at each voxel (3dDespike, AFNI)^16^. Dummy scans were automatically detected and removed from each EPI. If dummy scans are detected, the median of these volumes provides a volumetric EPI image as reference, given their higher anatomical contrast. Otherwise, a volumetric EPI image was derived using a trimmed mean across the EPI frames, after an initial motion realignment step. Using this volumetric EPI as a target, the head motion parameters are estimated by realigning each EPI frame to the target using a rigid registration. To derive an alignment to common space, structural images are initially corrected for inhomogeneities and then registered together to allow the alignment of different acquisition sessions. This is done by generating an unbiased data-driven template through the iterative nonlinear registration of each image to a dataset average, where the average is improved at each iteration (https://github.com/CoBrALab/optimized_antsMultivariateTemplateConstruction)^17^. After aligning the acquisition sessions, this newly generated unbiased template is then registered, using nonlinear registration, to an external reference atlas. To correct for EPI susceptibility distortions, the volumetric EPI is also subjected to inhomogeneity correction and then registered using nonlinear registration to the anatomical scan from the same MRI session, allowing calculation of the required geometric transforms to recover brain anatomy^18^. Finally, after calculating the transformations required to correct for head motion and susceptibility distortions, slice timing correction was applied to the time series (3dTshift)^16^ , then transforms were concatenated into a single resampling operation (avoiding multiple resampling) which is applied at each EPI frame, generating the preprocessed EPI time series in native space^19^. Preprocessed time series in common space are also generated by further concatenating the transforms, allowing resampling to the reference atlas.

Confound correction was performed using RABIES. First, voxelwise detrending was applied to remove first-order drifts and the average image. Selected nuisance regressors were then used for confounding regression. More specifically, using ordinary least squares regression, the 6 rigid-motion parameters and the mean signal from the WM and CSF masks were modeled at each voxel and regressed out. We converted time series to percent BOLD fluctuations by dividing by the grand mean signal across voxels and multiplying by 100.

### fMRI analysis

We analyzed Group ICA, seed-based functional connectivity, and ROI-to-ROI graph connectivity using RABIES with the Analyze pipeline options. We used the SIGMA atlas for ROI.

We ran Group ICA with 12, 15, and 20 independent components for validation, but we focused on the 12-component ICA results. We applied a spatial Gaussian smoothing filter (nilearn.image.smooth_img)^20^ with a 0.3mm full width at half maximum (FWHM) for the group ICA. We then calculated the power spectral density (PSD) for each independent component (DMN, dpAN, and CBN, identified by visual inspection) derived from the RABIES group ICA process. We computed the signal spectrum using a TR of 2 s as the sampling interval, after removing the mean and smoothing (using the spectrum function in R with smoothing parameter spans = 5,5). We restricted the analysis to frequencies between 0.01 and 0.25 Hz and show results as power spectra, with frequency in Hz and power on a logarithmic scale.

For the functional connectivity (seed-based and graph connectivity), we applied Gaussian smoothing and a bandpass filter from 0.008 to 0.25 Hz in the RABIES confound correction step. For the seed-based functional connectivity, we used both left and right regions from the SIGMA atlas (regions of interest: prelimbic, retrosplenial cortex, and cingulate cortex). Then we estimated significance using FSL’s randomize function, correcting for multiple comparisons using a standard setup. We analyzed graph connectivity from SIGMA regions by estimating correlations between nodes using RABIES. The nodes were selected by the most common agreement of areas of the DMN, SN, and EN.

## Results

We obtained ICA maps using FSL’s Multivariate Exploratory Linear Decomposition into Independent Components (MELODIC) tool to generate 12, 15, and 18 independent components, which would produce the brain networks of interest via the RABIES pipeline. Networks were visually inspected to assess feasibility and distinguish them from noise components. Noise components were excluded from the analysis. The three identified networks were reliably identified in all group ICA decompositions, with minimal differences across runs. The three include the default mode network (DMN) at components 4/1, 4/1 and 5/2 for the 12--, 15-- and 18-component solutions, respectively; the dorsal posterior association network (dpAN) at 12/3, 11/5 and 15/5, and the cerebellar brainstem network (CBN) at 2/11, 1/12 and 1/13. All three were recovered in both sessions and at all three model orders , confirming that network identification was not an artifact of model order.

### Default Mode Network

The Group ICA results show (Fig. 1) hypoconnectivity in the posterior portion of the DMN and hyperconnectivity in the anterior part of the DMN (axial images on the right-hand side of Fig. 1), as shown in humans (reviewed in Zhang and Volkow^10^).

**Figure 1.**
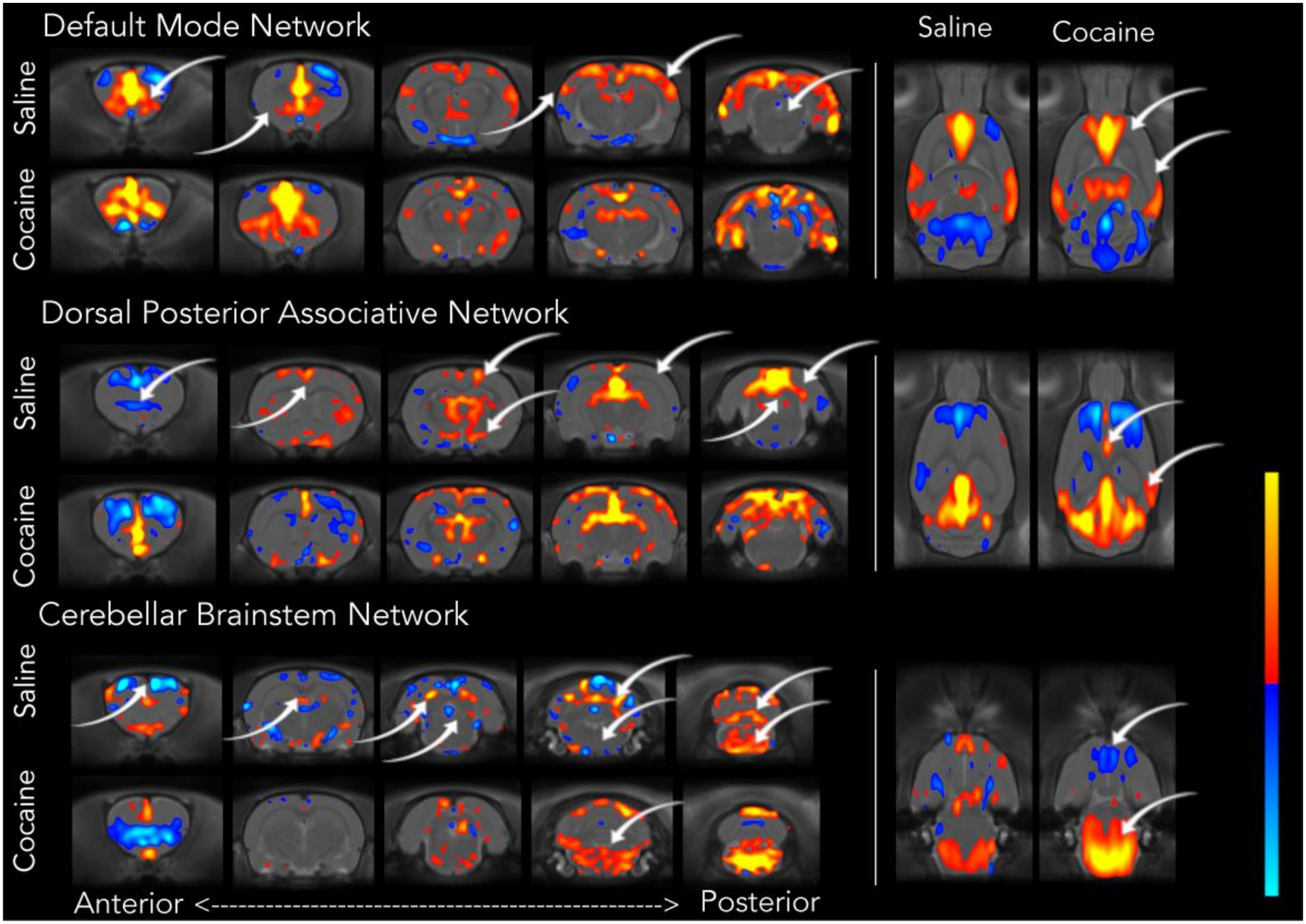
Cocaine induces hyperactivity in rodent brain networks. Group ICA analysis reveals abnormalities in three networks identified in pre- and post cocaine administration during the fMRI session

Under saline the DMN showed expected connectivity patterns according to the rodent literature, with positive connectivity along the anterior midline through prelimbic and cingulate cortices and extending caudally over retrosplenial and posterior parietal association cortices^21^.

Cocaine caused increased FC in dorsolateral orbital cortex and in ventral and lateral olfactory bulb while decreasing FC in rostral prelimbic cortex (S18, x = 5.3); more caudally, connectivity increased in lateral prelimbic cortex and primary cingulate cortex but decreased in medial prelimbic cortex, with reduced anticorrelation in the primary motor cortex (S17, x = 4.8). The anterior division therefore showed a lateral shift, with coupling of lateral prelimbic and cingulate components and decoupling of medial and rostral prelimbic areas.

In posterior sections, connectivity increased across the dentate gyrus, granular B and dysgranular retrosplenial cortices, subiculum, basal forebrain, ventral lateral entorhinal cortex and perirhinal area 36 (S12, x = −1.8; S11, x = −3.6; S9, x = −5.5; S8, x = −7.5) and decreased across neocortical sensory and association regions, including lateral and medial parietal association cortex, primary somatosensory cortex, dorsal secondary auditory cortex and ectorhinal cortex (S11; S8). Anticorrelation of the hypothalamic region was also reduced (S12).

The dominant DMN effect was a redistribution between the limbic core of the network and its neocortical exterior: retrosplenial, hippocampal and entorhinal/perirhinal components showed increased connectivity, while parietal association and primary sensory components decoupled. At the group level, this appears in the axial sections as enhanced anterior midline connectivity together with expanded negative connectivity over posterior neocortex (Fig. 1, axial panels at right)

### Dorsal-Posterior Association Network

At baseline, the dpAN showed strong negative functional connectivity across anterior regions with strong positive FC through posterior midline and dorsal structures.

Cocaine increased connectivity, posteriorly, in the primary visual cortex and its monocular subdivision, the deeper layers of the superior colliculi, thalamus, postero-caudal parietal cortex, retrosplenial dysgranular cortex and middle cerebellar peduncle, and decreased FC in the external cortex of the inferior colliculus (S10, x = −5.1; S7, x = −8.4). Connectivity also increased in the medial molecular layer of the cerebellum and in the brainstem (S6, x = −10.8; S3, x = −13.9), at mid and anterior levels (fasciola cinereum, lateral basal forebrain, secondary motor cortex, primary and secondary cingulate cortex, entorhinal cortex, prelimbic cortex and olfactory bulb), but decreased in hypothalamic regions, fornix and striatum. Anticorrelation increased in corpus callosum, striatum and ventral/medial basal forebrain, but was reduced in medial primary cingulate and prelimbic cortex (S12, x = −2.3; S14, x = 0.4; S17, x = 4.3).

The dpAN therefore showed the most extensive gain in positive connectivity of the three networks, spreading laterally across posterior cortex and extending into regions not represented under saline. This is consistent with the dpAN being the network subsequently found to carry a selective, broadband increase in spectral power (Fig. 2).

**Figure 2.**
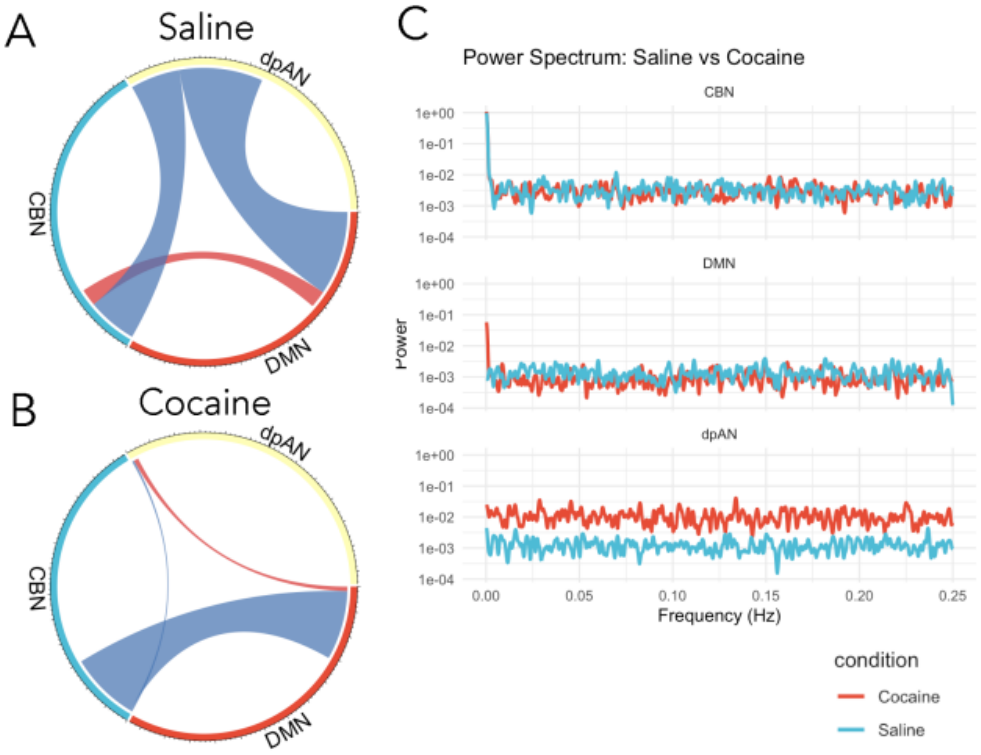
Between-group-level network and power spectrum analyses reveal distinct interactions in all three networks. Pre- and post-power analyses reveal that only the dpAN is altered post cocaine administration.

### Cerebellar Brainstem Network

Under saline conditions, the CBN comprised anterior negative connectivity, with mixed positive and negative FC in subcortical areas, and strong connectivity over the posterior cerebellum.

Cocaine caused an increase in connectivity within the dorsal, medial-caudal and ventral-caudal molecular layer of the cerebellum and in the brainstem, including the rostral brainstem, while decreasing FC in the medial-caudal molecular layer and in the granule cell layer of the cerebellum (S3, x = −14.3; S6, x = −10). Anticorrelation across the cerebellar molecular layer was broadly reduced (S6). Connectivity was also increased in the retrosplenial dysgranular cortex and middle cerebellar peduncle, with a decrease in the parasubiculum (S8, x = −8).

Beyond the cerebellum and brainstem, connectivity decreased in the hippocampus (dentate gyrus, fasciola cinereum) and hypothalamic region, with reduced anticorrelation of caudal entorhinal cortex and of medial and lateral parietal association cortex (S11, x = −4). At anterior levels, connectivity decreased in basal forebrain, dysgranular insular cortex, olfactory bulb, entorhinal cortex and primary motor cortex, with cocaine introducing anticorrelation in basal forebrain, rostral entorhinal cortex, striatum and primary motor cortex (S15, x = 1.2; S17, x = 4.5).

The CBN thus became more strongly and more exclusively connected within the cerebellar regions and brainstem under cocaine, with the forebrain contributions present at baseline either lost or converted to anticorrelation — visible at the group level as an intense posterior cerebellar focus in the cocaine axial section (Fig. 1, lower panel).

Power analysis of the group ICA components (Fig. 2) shows that the DMN is negatively correlated with dpAN (r = -0.28) and weakly positively correlated with CBN (r = 0.06).

Meanwhile, dpAN and CBN show a negative correlation (r = -0.17). This structure is altered by cocaine, shifting the DMN connectivity profile by showing a positive correlation between DMN and CBN (r = -0.23) and a weak positive correlation with dpAN (r = 0.02). Meanwhile, the dpAN-CBN correlation basically disappears (r = -0.01). The power analysis of these ICs shows that cocaine does not alter DMN or CBN but increases the power of the dpAN by tenfold (from 0.001 to 0.01), suggesting an increase in the variance of this IC.

Traditional functional connectivity of key DMN (retrosplenial cortex, prelimbic, and cingulate cortex) areas shows several altered connectivity profiles (Fig. 3). The anterior cingulate showed increased connectivity with the motor cortex, entorhinal cortex, and retrosplenial cortex, but reduced connectivity with the insula and hippocampus (CA3 and dentate gyrus). The prelimbic cortex showed altered connectivity with the somatosensory cortex (reduced with the barrel field but increased with the trunk) and increased connectivity with the basal forebrain and brainstem. The retrosplenial cortex showed increased connectivity with the brainstem and entorhinal cortex but reduced connectivity with the anterior cingulate cortex and the inferior colliculi.

**Figure 3.**
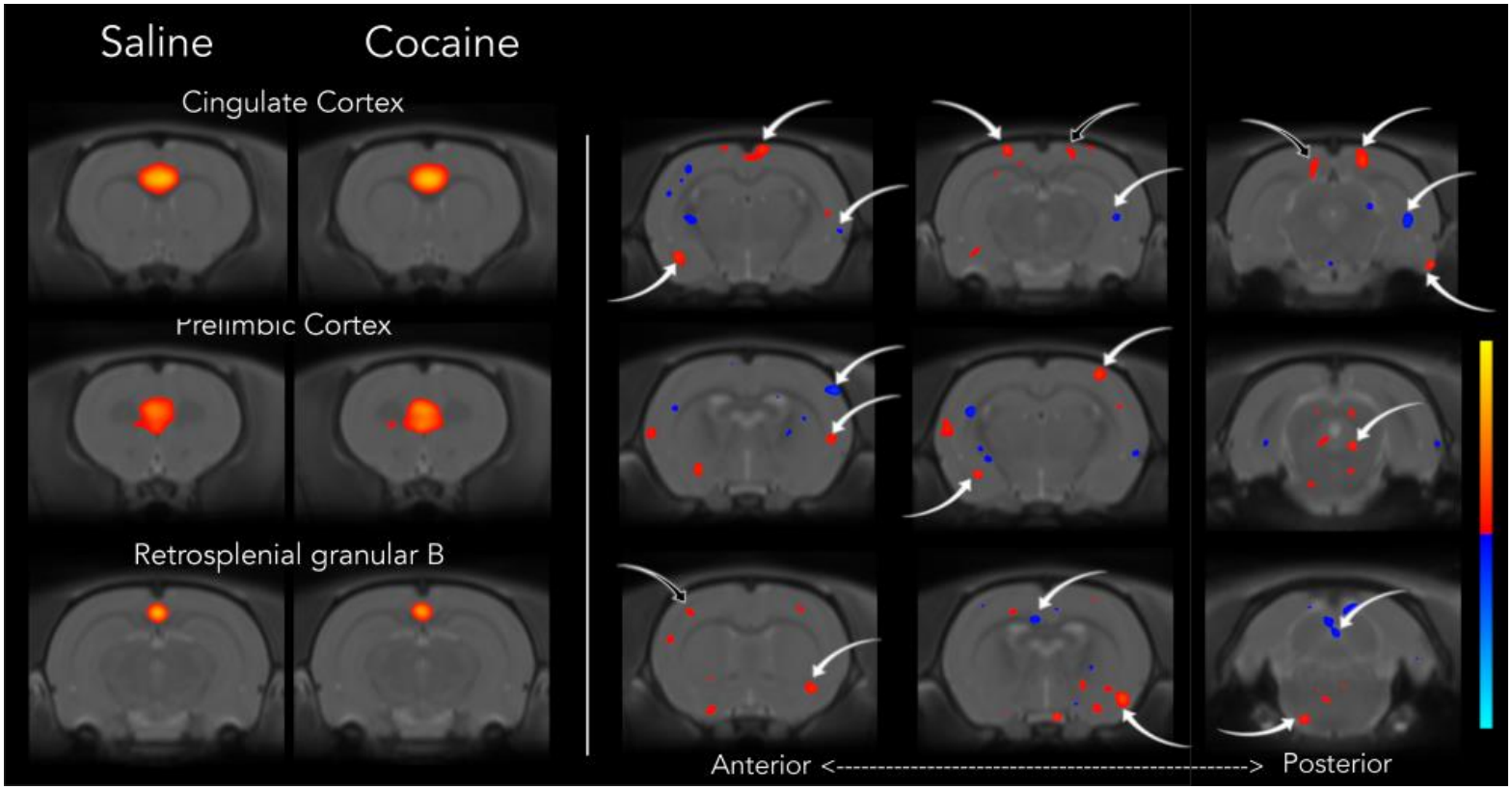
Cocaine confirms alterations in connectivity in frontal regions highlighted in the group ICA. Black arrows indicate trends (t > 1.5 but uncorrected p < 0.05). White arrows indicate significantly higher (orange) or lower (blue) functional connectivity assessed with FSL’s randomize function, corrected for family-wise error.

Network analysis of connectivity matrices shows several trends in the connectivity following cocaine administration (Fig. 4, top). There are eleven changes in connectivity between the DMN, dpAN, and CBN, six of which fall between DMN and dpAN. Within-network connectivity of DMN shows two altered connections, and within dpAN shows three altered connections.

**Figure 4.**
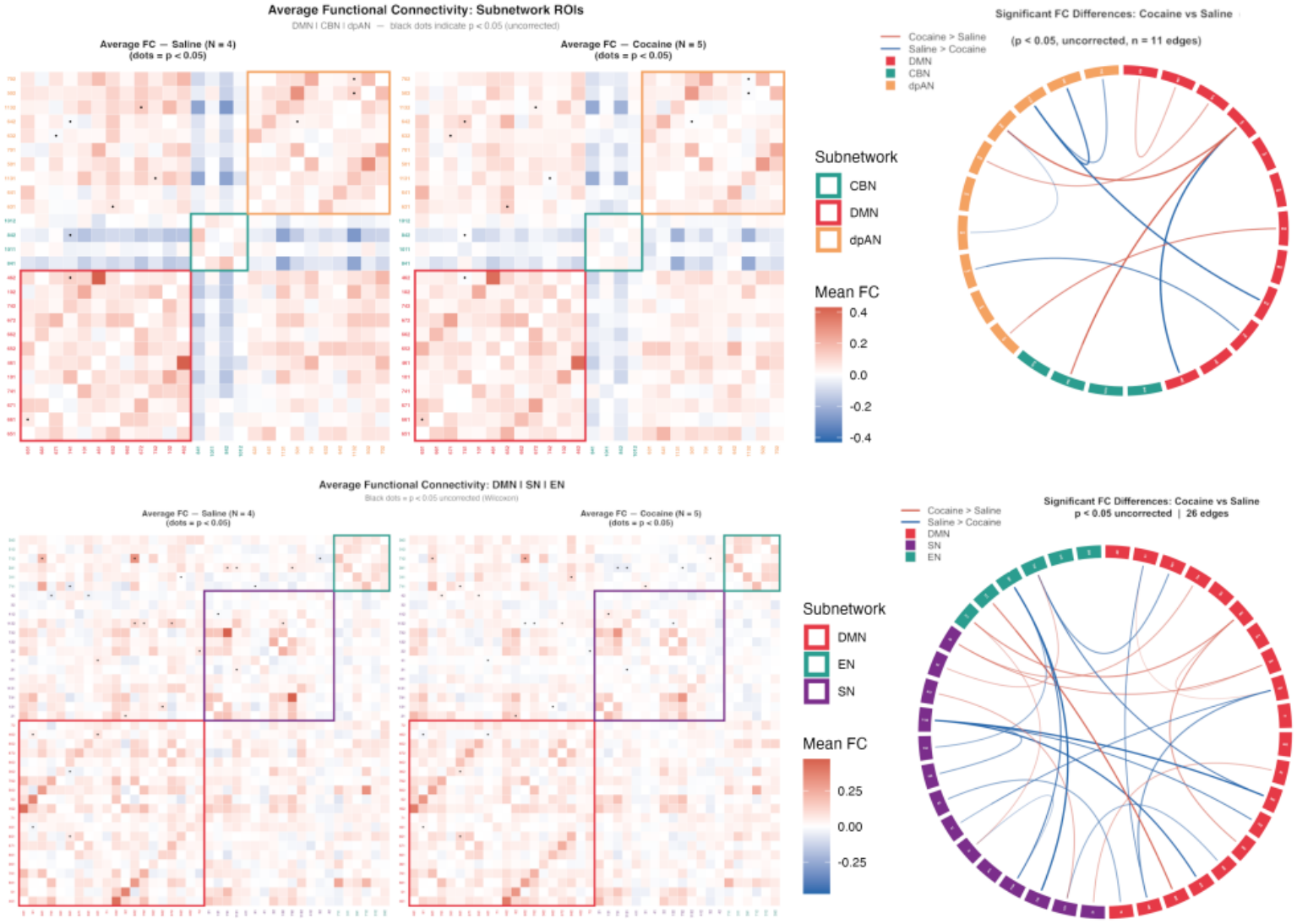
Triple network connectivity alterations with cocaine administration. Seed-based analysis highlights several connections altered with cocaine administration. Most altered connections represent between-network interactions, suggesting that cocaine administration mainly disrupts between-network functions relevant to motivated behaviors.

An interesting model of brain connectivity is the triple network, which contains the DMN and incorporates the salience and executive control networks (Fig. 4, bottom). These networks show 26 altered edges. Of these, 18 alterations are between TN network connections, and only 8 are within the TN network. Within the DMN network, there are the most changes (five), and three within the SN. Five altered connections are shared between the SN and EN, four between DMN and EN, and nine between DMN and SN.

## Discussion

The resemblance of human DMN alterations (hypoconnectivity and hyperconnectivity of the posterior and anterior DMN, respectively) demonstrates the translational value of rodent models for replicating human findings in RSNs and the usefulness of fMRI in preclinical models. However, another problem seemingly arises. The human finding corresponds to subjects with CUD, while ours corresponds to a cocaine pharmacological intervention in naïve rodents. Therefore, they do not correspond to the same effect. We reason that the human finding reflects a persistent DMN modification, whereas ours reflects a transient reconfiguration, even though they appear the same under these conditions. This posits the idea that RSN modification in CUD is a plastic pharmacological reconfiguration driven by unconscious drug effects on the brain. This seemingly works as a quasi-Hebbian plasticity reconfiguration: neurons that fire together wire together. Hebbian learning is facilitated by cocaine in the prefrontal cortex;^22^ however, it may be possible that this effect may extend to most generic potentiation of RSNs, particularly the DMN, facilitating the transition to CUD.

DMN increased correlation with CBN under cocaine may be due to a strong pharmacological effect of the drug within midbrain structures such as the VTA, inducing a restructuring of this interaction.^23^ Even though we did not measure behavior, this report is fundamental neurobiological/pharmacological changes with its impact on behavior still unelucidated. Nonetheless, RS functional connectivity (i.e., not assessed during behavior) relates to behavior, as discussed, with OFC to mStr and PrL to vStr mediating go and stop signals, respectively.^8^ Similarly, alterations to resting-state networks, including the DMN, have been extensively shown to relate to altered behavior, and their restoration or modification improves pathological behavior. The DMN interactions are not only associated with discrete regions but other relevant networks.

The default mode network (DMN), salience network (SN), and executive network (EN) have been postulated as a ***triple network*** integrating psychopathology reflecting aberrant saliency and cognitive dysfunction,^24^ and they are all altered with the chronic use of cocaine. DMN is a network in charge of “self-monitoring and social functions,” ^24^ its hyperactivity has been shown to affect drug reactivity and cognitive control performance.^25,26^ In addition, the SN, a network in charge of “detecting and orienting to salient external stimuli and internal events,” ^24^ shows reduction with chronic cocaine use,^27^ and its interactions with DMN are reduced in cocaine users.^28^ Meanwhile, the EN, a network “responsible for high-level cognitive functions such as planning, decision making, and the control of attention and working memory,” ^24^ and its altered connectivity predict cocaine relapse,^29^ reductions in connectivity during abstinence are associated with reward processing,^30^ and increases its connectivity with cocaine-related stimuli.^31^

### Limitations

The proposed approach requires anesthesia for the fMRI component. Cellular and neurophysiological responses to pharmacological agents are preserved in distributed networks of anesthetized rats.^32^ Significant evidence supports the ability of RSFC to capture translationally relevant networks resembling those of awake rats using a combination of medetomidine and isoflurane sedation protocols;^33^ however, we cannot rule out potential confound with anesthesia. A second constraint is sample size. With less than six animals, power is limited, and effect sizes estimated from samples of this size may be inflated. The within-subject design offsets this to a degree, since each animal serves as its own control; nonetheless, several of the analyses reported here are descriptive comparisons of group-level component maps rather than inferential tests, and the findings should be regarded as establishing the feasibility of the approach and generating hypotheses. Replication in a larger cohort, with a priori defined regions of interest and formal correction for multiple comparisons, is required to establish the reliability of the effects described.

Only male rats were studied, which limits the generalizability of these findings. The response to self-administer cocaine differs by sex: female rats acquire cocaine self-administration more rapidly, and self-administer at a higher rate than males, and cocaine-induced locomotor activity and self-administration vary across the estrous cycle^34^. The pharmacological effects produced by cocaine may differ in magnitude or region in females. Additionally, brain-wide functional connectivity is sexually dimorphic; resting-state functional connectivity in awake rats differs between sexes both regionally, with females showing stronger hypothalamic and males’ stronger striatal connectivity, and at the systems level, with females showing greater segregation within cortical and subcortical systems and males showing greater cortico-subcortical interaction^35^. Future work should include both sexes with sufficient power to test sex as a biological variable.

## Acknowledgments

UNTHSC DRI pilot grant and NIDA K25DA047458 grant.

